# A distributed auditory code for sound source localization in fishes

**DOI:** 10.64898/2026.12.01.770664

**Authors:** Loranzie S. Rogers, Jonathan T. Perelmuter, Elijah Berger, Nicholas R. Lozier, Brooke J. Vetter, Sujay Balebail, Thomas D. Quigley, Orphal Colleye, Robert A. Mohr, Ashwin Bhandiwad, Andrew H. Bass, Julian L. Davis, Andrew D. Brown, Paul M. Forlano, Joseph A. Sisneros

## Abstract

In terrestrial vertebrates, spatial hearing relies on comparing inputs between the two ears; however, in fishes, such comparisons are limited by the high speed of sound underwater and the small effective separation of the ears. Concurrent acoustic particle motion and pressure detection appears to enable localization in a specialized subset of fishes, but the mechanism utilized by most fishes remains unknown. Here, combining behavioral assays, neuroanatomical tracing, hair cell orientation mapping, and vector-weight modeling in the midshipman fish (*Porichthys notatus*), we show that sound localization does not depend on any single auditory inner ear organ or on bilateral integration. Rather, convergent projections from auditory organs onto shared auditory hindbrain nuclei, together with complementary hair cell orientation patterns spanning 3D space, support the reconstruction of sound direction. This distributed architecture provides a robust particle motion based solution for underwater directional hearing and may reflect an ancestral vertebrate strategy for sound localization.

**Summary:** Acoustic particle motion signals detected by distributed, directionally sensitive auditory hair cells converge within shared hindbrain circuits, enabling reconstruction of sound source direction and providing a general framework for sound source localization in fishes.

## Introduction

Accurate detection and localization of sound are fundamental sensory capabilities that support essential behaviors including prey detection, predator avoidance, navigation, social communication, and mate attraction^1,2^. In tetrapods, decades of behavioral, physiological, and neuroanatomical research have identified the physical acoustic cues (primarily interaural time [ITD] and interaural level differences [ILD]) and neural computations that underlie directional hearing^3^. In contrast, how fishes, the most taxonomically diverse group of extant vertebrates, localize sound sources remains poorly understood, including the specific sensory cues, computational strategies, and underlying neural circuitry that enable directional hearing.

Directional hearing cues exploited by tetrapods (ITD and ILD) are presumed to be largely unavailable to fishes because sound travels more than four times faster in water than in air, fish ears are close together, and their bodies are roughly the same density as the surrounding medium, yielding little acoustic separation to generate conventional interaural differences^4^. While a subset of fishes possess specialized connections between the swim bladder and inner ear that aid sound source localization by providing access to sound pressure-derived cues^5^, most fishes (∼70%) lack such pressure-coupling specializations^6^, suggesting that the ancestral mechanism for directional hearing likely depended on a different strategy. One mechanism posits auditory end organs function as inertial accelerometers that encode particle motion, a directional vector stimulus, through populations of directionally sensitive auditory hair cells whose orientations vary within and across sensory epithelia^7,8^. Under this model, sound source direction could be reconstructed by integrating acoustic particle motion inputs across uniquely oriented auditory end organs and, potentially, across ears^9^. However, the contributions of individual auditory end organs, and the role of vector integration in underwater sound source localization, remain largely untested.

Here, we exploit the robust phonotaxis behavior of the highly vocal plainfin midshipman fish in response to ecologically and behaviorally relevant acoustic stimuli to investigate how fishes lacking explicit swim bladder-inner ear linkages localize sound sources in a cue-constrained environment. We show that a general solution for sound source localization in fishes arises from a distributed sensory array in which the three paired auditory end organs detect complementary particle motion signals that converge bilaterally onto shared auditory hindbrain nuclei that project to auditory midbrain regions. Functional perturbation experiments demonstrate that this organization is remarkably robust, consistent with redundant and convergent neural circuitry. Finally, computational modeling of hair cell orientation patterns shows that the combined activity of these sensory populations collectively provides an accurate representation of three-dimensional particle motion vectors that closely matches behavioral performance. Together, our findings suggest a distributed code for underwater spatial hearing in fishes based on vector integration of inputs from intrinsically directional auditory hair cells. This solution may reflect an ancestral vertebrate strategy for sound source localization that predates the evolution of pressure-based binaural hearing in aquatic and terrestrial vertebrates.

## Results

### Phonotaxis behavior in reproductive female midshipman

We investigated mechanisms of underwater sound source localization in the plainfin midshipman fish (*Porichthys notatus*, **Fig. 1a**), a highly vocal marine teleost fish that relies on acoustic communication for successful mating^10–13^. During the breeding season, nest building males produce long-duration advertisement calls (**Fig. 1b**) that evoke robust, unconditioned phonotaxis in gravid females toward the sound source in both natural and controlled playback contexts^14–18^. This highly stereotyped behavior, which can also be elicited in controlled settings where the physical properties of the sound field can be manipulated^16,17^ (**Fig. S1a**), provides a tractable system for identifying the role of the auditory inner ear end organs in sound source localization. To further mimic natural acoustic conditions during the breeding season, we conducted outdoor behavioral trials under dim red light during the midshipman’s active nocturnal period (22:00 – 04:00) in a large, circular concrete tank equipped with overhead tracking to monitor fish trajectories (**Fig. 1c and d**)^14,16^.

**Figure 1.**
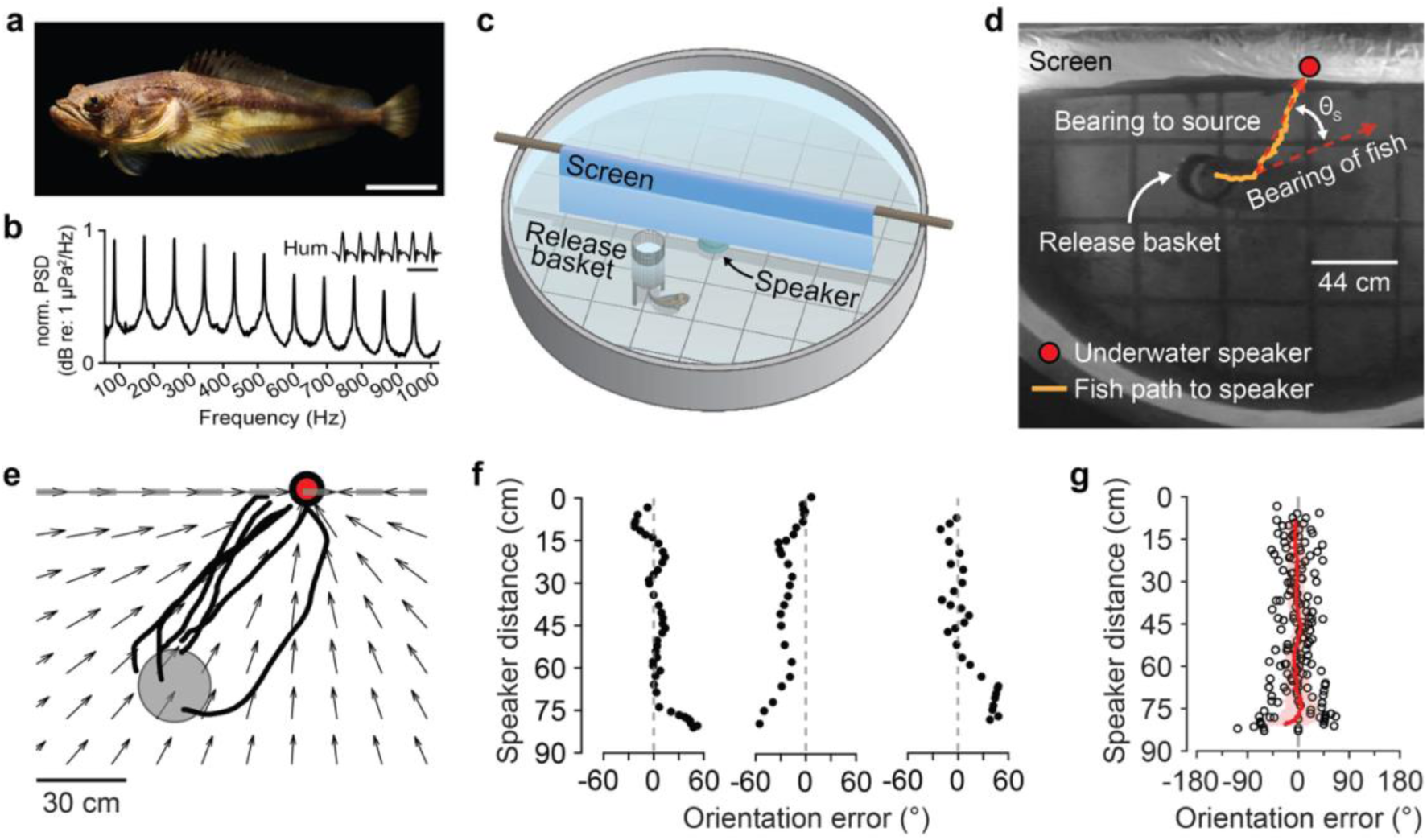
Reproductive female plainfin midshipman exhibit robust phonotaxis to behaviorally relevant auditory stimuli. **a**, Female plainfin midshipman (*Porichthys notatus*). Scale bar = 2.5 cm. **b**, Normalized power spectral density (dB re: 1 μPa^2^/Hz) curve of a representative male courtship “hum”. The hum is characterized by a narrowband fundamental frequency centered between 80-100 Hz. *Inset:* Corresponding waveform of the hum. Scale bar represents 2.5 ms. **c**, Schematic of outdoor circular concrete phonotaxis arena (4m dia., 0.75 m depth, 0.5 m water depth). An underwater monopole speaker (UW30, Bosch, Grasbrunn, Germany) was suspended above the tank floor at the center of the arena and an opaque screen was suspended across the tank diameter directly in front of the speaker to remove any visual cues that may affect midshipman sound source localization behaviors. Fish were released from a mesh cylinder positioned approximately 0.9 m from the speaker. **d**, Overhead video still image showing the tracking of fish orientation relative to the sound source. Orientation error (θ_S_, deg) was defined as the angular deviation between the fish’s swimming trajectory relative to the sound source. **e,** Representative trajectories of sham-operated control females displaying positive phonotaxis (black traces). The gray circle indicates the release basket; the red dot denotes the position of the underwater speaker; the gray dashed line represents the opaque screen; arrows denote acoustic particle motion vectors. **f,** Orientation error (θ) of three representative fish plotted as a function of their distance from the sound source. **g**, Aggregate orientation error data of positive phonotaxis response trajectories. Open circles represent individual orientation errors along a fish’s path to the sound source; the red line represents the moving average, and the shaded region represents the moving standard error of the mean (SEM).

Leveraging this system, we first assessed the phonotactic behavior of sham-operated females (hereafter referred to as controls) to establish that animals still effectively localized a sound source following surgical manipulations (see Methods for sham-operation details). Localization was determined in response to a monopole speaker emitting low-frequency acoustic stimuli that approximated the fundamental frequency and intensity of the male midshipman advertisement call (**Fig. 1b; S1b**)^19^. Using this approach, we observed that 9 control females (n = 30) exhibited positive sound source localization responses. This corresponds to a positive response rate of 30%, which is substantially lower than that reported in our previous studies utilizing non-surgically manipulated females (73%)^16^, indicating that surgery and anesthesia altered response probability. Nonetheless, females that responded positively to the sound source displayed robust and consistent phonotaxis, characterized by immediate and directed swimming toward the sound source (**Video S1**). Trajectories were closely aligned with the sound field’s particle motion vectors, suggesting reliance on these local acoustic cues for orientation (**Fig. 1e-g**). Notably, fish maintained alignment with particle motion vectors up to approximately 80 cm from the sound source, with average orientation errors centered near 0° (**Fig. 1g**). These results reaffirm our previous findings that gravid females utilize local particle motion cues for accurate sound source localization^15–17^ and provide a basis for assessing the role of the auditory end organs in sound source localization.

### Convergent central auditory circuitry supports sound source localization

How does the fish auditory circuitry support sound source localization? The auditory inner ear of the plainfin midshipman, similar to other teleost fish, is comprised of three otolithic end organs, the saccule, lagena, and utricle (**Fig. 2a**), which respond to acoustic particle motion and mediate auditory reception^20–22^. These end organs are particularly well adapted for detecting low-frequency, behaviorally relevant acoustic signals, such as the advertisement calls produced by conspecific males during courtship^20–22^; however, their relative contribution to peripheral and central auditory processing remains unclear.

**Figure 2:**
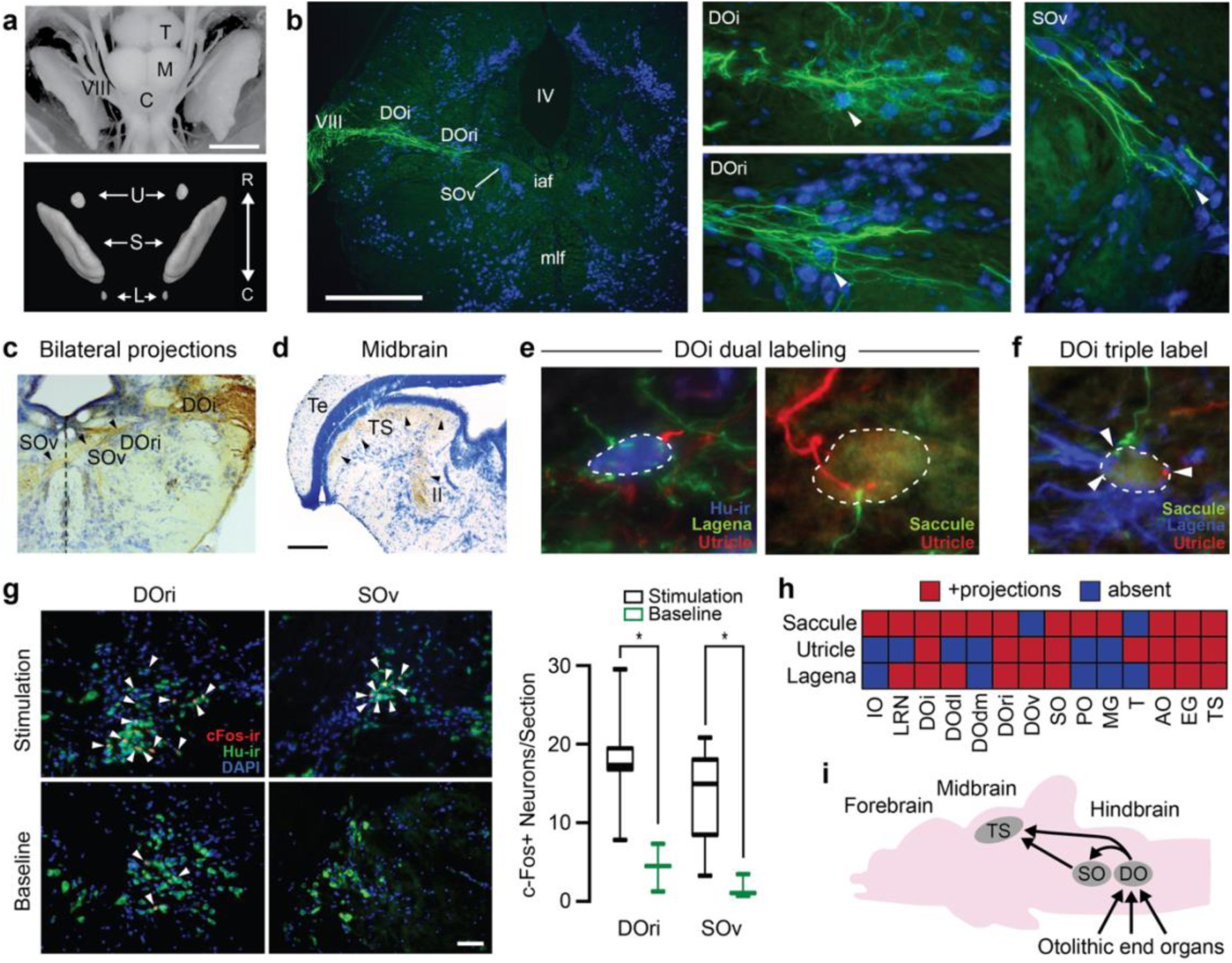
Neuroanatomy of the plainfin midshipman auditory system. **a**, Dorsal view of the brain and otic capsules with a micro-computed tomography reconstruction of the inner ear showing the spatial arrangement of three otolithic end organs. Scale bar = 4 mm. Abbreviations: eighth cranial nerve (VIII), cerebellum (C), midbrain (M), telencephalon (T), utricle (U), saccule (S), and lagena (L). Scale bar = 3 mm. **b,** Central projections from the lagena to hindbrain auditory nuclei. Fluorescent neurobiotin (green) backfills of the lagenar nerve reveal dense projections to the intermediate division of the descending octaval nucleus (DOi), rostral intermediate division of the descending octaval nucleus (DOri), and the ventral division of the secondary octaval nucleus (SOv). Higher magnification images show labeled terminals on somata (arrowheads). Abbreviations: fourth ventricle (IV), internal arcuate fiber tract (iaf), and medial longitudinal fasciculus (mlf). Scale bar = 500 μm. **c**, Representative ipsilateral saccular projection to contralateral SOv. The dotted line indicates the midline of the transverse section; the arrows track fibers crossing the midline. **d**, Transneuronal biocytin labeling of ascending midbrain projections of the lagenar branch of VIII shows fibers in the lateral lemniscus (ll) terminating in the torus semicircularis (TS) (arrowheads, brown/yellow precipitate). Abbreviations: midbrain tectum (Te). Scale bar = 200 μm. **e**, Fluorescent micrographs illustrating dual neurobiotin-conjugated backfills of auditory nerve fibers projecting to shared nuclei within the intermediate division of the descending octaval nucleus (DOi). **f**, Fluorescent micrographs illustrating triple neurobiotin-conjugated backfills of auditory nerve fibers projecting to shared nuclei within the intermediate division of the descending octaval nucleus (DOi). **g**, Functional activation of hindbrain auditory nuclei. Photomicrographs show cFOS immunoreactivity (red) in DOri and SOv at baseline (no stimulus) and following particle motion stimulation (80-100 Hz, near the fundamental frequency of type I male mating calls). Both DOri and SOv neurons show increased neuronal activation in stimulated animals (n = 7) compared to controls (n = 4). **h**, Summary diagram of shared and distinct projection patterns from each otolithic end organ. Red indicates the presence of projections from a given end organ to each auditory region; blue indicates absence. Abbreviations: inferior olive (IO), lateral reticular nucleus (LRN), intermediate division of DO (Doi), dorsolateral division of DO (DOdl), dorsomedial division of DO (DOdm), ventral dorsolateral division of DO (DOv), secondary octaval nuclei (SO), posterior octaval nucleus (PO), magnocellular octaval nucleus (MG), tangential octaval nucleus (T), ascending octaval nucleus (AO), eminentia granularis (EG) **i**, Schematic of auditory circuity illustrating that the saccule, lagena, and utricle have shared projection targets of hindbrain dorsal octaval nuclei (DO) and secondary octaval nuclei (SO), which project to the torus semicircularis (TS), a major auditory region of the midbrain.

To define the anatomical organization of the midshipman auditory system, we used transneuronal tracers to label the sensory macula and afferent neurons of each end organ, revealing their central projections and points of convergence. Bulk fills of these auditory end organs consistently labeled overlapping inputs to hindbrain auditory nuclei, including the intermediate (DOi) and rostral intermediate (DOri) divisions of the descending octaval nucleus (DO) and the ventral division of the secondary octaval nucleus (SOv) (**Fig. 2b and S2a**). Each end organ also gave rise to decussating fiber tracts that projected to the contralateral SOv (**Fig. 2c**), indicating that input from individual ears can provide bilateral inputs to the hindbrain. Additionally, labeling revealed bilateral input to the anterior octaval nucleus (AO), the eminentia granularis (EG) at the base of the cerebellum, and the torus semicircularis (TS), a major midbrain auditory processing center (**Fig. 2d**)^23–25^, thus suggesting potential sites for binaural integration throughout the ascending auditory pathway.

Although these experiments demonstrated that projections from different end organs run parallel to each other and have regional overlap (**Fig. 2b-d and S2a**), they did not establish whether inputs from different organs converge onto shared neurons. Therefore, we next performed combinatorial labeling using spectrally distinct fluorescent-biotin tracers to determine if inputs from multiple end organs converge onto the same neurons. Indeed, dual-labeling of various end organ combinations revealed convergence onto single neurons within the descending octaval nucleus (DOi) (**Fig. 2e and S2b**). Additionally, triple neurobiotin labeling allowed for identification of DOi hindbrain neurons that receive convergent inputs from all three auditory end organs (**Fig. 2f and S2c**). Thus, convergent input from multiple otolithic end organs onto individual DOi neurons provides a candidate anatomical substrate for early multi-organ integration in the auditory hindbrain.

While all auditory end organs projected to overlapping regions of the hindbrain (**Fig. 2b-f and S2**), it remained unclear whether these shared targets are functionally responsive to behaviorally relevant acoustic stimuli. To test whether specific hindbrain nuclei mediate early integration of auditory inputs, we exposed fish to particle motion stimulation at 80–100 Hz using a shaker-table system, which approximates the fundamental frequency of the male advertisement call. We then quantified immediate early gene cFOS immunoreactivity (cFOS-ir) as a proxy for neural activity across hindbrain regions. Following exposure to particle motion stimulus, we observed a significant increase in cFOS-ir-positive neurons in the hindbrain DOri and SOv when compared to unstimulated control animals (**Fig. 2g**; Student’s t-test, p<0.05). These findings indicate that these two hindbrain nuclei are actively recruited by low-frequency acoustic stimulation and identify them as sites of early auditory integration and processing.

Taken together, these results demonstrate that although each otolithic auditory end organ forms distinct projections onto midbrain-projecting hindbrain neurons (**Fig. 2h**), their inputs converge on common targets within the ascending auditory pathway (**Fig. 2i**). Additionally, these shared projection sites, including the DOri and SOv, which are considered homologous to the mammalian superior olive that receives bilateral auditory inputs^26^, are responsive to behaviorally salient acoustic stimuli.

### Distributed auditory inputs support sound source localization

The convergence of all auditory end organs onto shared midbrain-projecting neurons within the hindbrain suggests that acoustic directional information may be distributed across multiple end organs and both ears. To test this prediction, we next functionally inactivated auditory end organs by surgically removing otoliths and assessed both the occurrence of positive phonotaxis and, among positively responding females, the trajectories taken to reach the underwater sound source. Given our earlier behavioral response results in control fish, only fish that exhibited normal, upright swimming following otolithic end organ removal were used during trials (**Fig. S3a**).

Because the saccule is the most commonly implicated end organ in fish hearing due to its comparatively large size (**Fig. 2a**) and demonstrated auditory sensitivity in most teleosts, including midshipman^27^, we first tested whether saccular input alone is sufficient for sound source localization. Following bilateral utricle and lagena removal in 31 reproductive females, 6% of fish (n = 2) localized the sound source (**Fig. 3a; Fig. S3b**). Although only two individuals exhibited positive phonotaxis toward the sound source, the swim trajectories of responders were tightly coupled with local particle motion vectors immediately upon exiting the release basket, with orientation errors centered near 0° (**Fig. 3a and S3c**). Thus, while localization performance differed relative to controls (e.g., response time and velocity; **Fig. 3d**), the saccule alone, in a subset of animals with severely compromised inner ear structure, provided sufficient directional acoustic information to support sound source localization.

**Figure 3:**
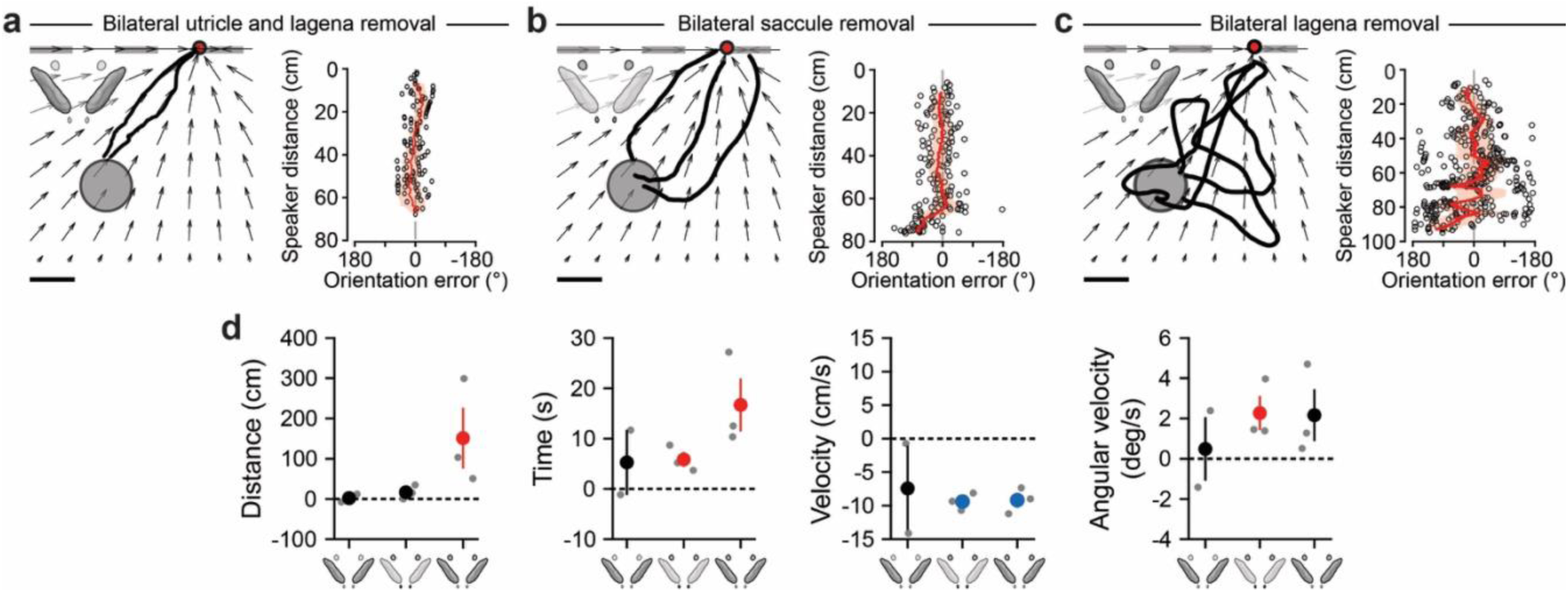
Midshipman can localize sound following bilateral end organ removal. **a**, bilateral utricle and lagena removal. **b**, bilateral saccule removal. **c**, bilateral lagena removal **a-c,** *Left panels (a-c):* Trajectories of individual fish during near-field sound source localization. The gray circle represents the release basket, the red dot indicates the location of the underwater speaker, the gray dashed line denotes the location of the opaque screen placed in front of the speaker to eliminate visual cues, and arrows denote acoustic particle motion vectors. The inner ear insets represent treatment groups, with the translucent end organs representing removed end organs. *Right panels:* Orientation errors (in degrees) of positive-responding fish along their trajectory as a function of distance from the sound source. Open and black circles represent raw orientation errors at successive positions along each path. The red line represents the moving mean of orientation error, while the shaded area denotes the moving standard error of the mean (SEM). **d,** Quantitative summary of sound source localization performance across treatment groups, with opaque end organs representing removed end organs. From left to right: time to reach the sound source (seconds), total distance traveled (cm), average velocity (cm/s), and angular velocity (deg/s). All data are normalized to the mean values of control fish. Gray dots represent individual fish; black dots indicate no significant difference from controls; red and blue dots indicate values significantly greater or less than controls (Mann-Whitney U test, *p* < 0.05), respectively. Data are plotted as means ± SEM.

These initial results indicate that localization likely benefits from combinatorial otolithic inputs, consistent with neuroanatomical results showing bilateral saccular projections to octaval nuclei (DOi, DOri, and SOv) that also receive inputs from other auditory end organs (**Fig. 2c, e, f and S2b-c**). Therefore, we next asked whether the saccule is necessary for sound source localization by assessing phonotaxis following bilateral saccular otolith removal. Of 24 reproductive females, 12.5% (n = 3) exhibited positive sound source localization (**Fig. 3b and S3d**), indicating the saccule is not strictly required. Among these individuals, swim trajectories were closely aligned with local particle motion vectors (Orientation error ∼0°) approximately 70 cm from the sound source (**Fig. 3b and S3d**). However, time to localize and swimming speed were significantly slower than controls (**Fig. 3d**), suggesting that fish may require longer sampling times of the acoustic sound field to localize sound sources accurately.

Given that the saccule is sufficient but not necessary to mediate sound source localization, we next assessed the role of the lagena, an end organ previously associated with sound pressure detection^20,28^, and the utricle, which has an auditory sensitivity that is seasonally modulated and, in some conditions, comparable to that of the saccule^21,29^. Following bilateral lagena otolith removal (n = 25), three (12%) fish exhibited positive phonotaxis and localized the sound source (**Fig. S3b**). However, their approach paths to the sound source were often exaggerated, with fluctuating orientation errors, particularly beyond ∼60 cm, and their swim speeds were more variable than in controls, consistent with less efficient localization and compensation by the remaining end organs (**Fig. 3c-d and S3e**). In contrast, unlike bilateral saccule or lagena removal, none of the 24 reproductive females tested after bilateral saccule and lagena removal displayed positive phonotaxis responses, indicating that utricular input alone is insufficient for sound localization (**Fig. S3b)**.

Because we observed positive phonotaxis following various bilateral auditory end organ removals and that projections originating from each ear project to both sides of the hindbrain (**Fig. 2c**), we next asked whether bilateral input is required for sound source localization. Specifically, we tested whether fish could localize a sound source using input from only one ear. To do this, we performed unilateral (left or right) inner ear end organ removals, thereby creating a monaural hearing condition. Among the 24 reproductive females tested under these conditions, 8% (n = 2) exhibited positive phonotaxis responses (**Fig. S4a and S3b**). For these two individuals, the time, distance, and speed to reach the sound source were comparable to those of control fish (Mann-Whitney U test, *p* > 0.05). Interestingly, the orientation error profiles of these two successful monaural fish differed markedly from each other and relative to controls (**Fig. S4b and S4c**). One fish, with the ear ipsilateral to the sound source intact, followed a relatively direct path to the speaker, closely tracking the local particle motion vector (**Fig. S4b, *left***). In contrast, the fish with the contralateral ear intact exhibited a broader, sweeping trajectory before reaching the sound source, occasionally overshooting and reorienting (**Fig. S4b, *middle***).

Together, these findings demonstrate that sound source localization does not absolutely depend on any particular auditory end organ or even bilateral auditory inputs. While the saccule is sufficient to mediate sound source localization, it is not strictly necessary as fish with only utricular and lagenar inputs still localized the sound source (**Fig. 3b**). Localization similarly persisted following lagenar removal (**Fig. 3c**). Only utricular input alone was insufficient to support localization behavior. Consistent with behavioral observations that multiple otolithic end organs contribute to localization, projections from all three otolithic end organs overlap within the octaval complex, and labeling from multiple organs converges onto individual DOi neurons (**Fig. 2e, f and S2b-c**). Complementing this anatomical evidence, behaviorally relevant particle motion recruits neurons within the DOri and SOv (**Fig. 2g**). Collectively, these behavioral, anatomical, and neural activation findings support the hypothesis that directional information is distributed across multiple otolithic end organs and integrated within populations of hindbrain neurons. This organization provides a potential anatomical basis for the persistence of sound source localization following sensory input loss and, in some individuals, with input from only one ear.

### A model of hair cell vector sensitivity

Although fish retained the ability to localize underwater sound sources following bilateral removal of auditory end organs, and even under monaural conditions, we observed marked impairments in their ability to orient along local particle motion vectors toward the sound source (**Fig. 3, S3 and S4**). This behavioral deficit suggested that precise encoding of particle motion direction may rely on the morphological organization of auditory end organs and their associated sensory receptors. To explore this possibility, we next examined how the spatial morphology of the inner ear and the orientation of hair cells contribute to encoding directional acoustic cues and support sound source localization. Using fluorescence labeling of the actin-rich stereocilia hair cell bundles, we first mapped the 2D directional sensitivity of hair cells across each end organ’s epithelium at a spatial resolution of 100 × 100 μm, thus allowing us to calculate the average axis of best sensitivity for each region (**Fig. S5a**). Leveraging contrast-enhanced micro-computed tomography, we then obtained high-resolution 3D reconstructions of the midshipman inner ear (**Fig. S5b**), providing the anatomical framework for integrating 2D hair cell vector maps with the 3D spatial orientation of each otolithic organ epithelium (**Fig. S5a and b**). Together, this approach allowed for the generation of a comprehensive model of hair cell vector sensitivity across the inner ear, enabling us to simulate the directional tuning of hair cells across the epithelium while accounting for the unique morphology of each end organ (**Fig. S5c**).

Given the distinct anatomical positions and orientations of the auditory end organs, we next assessed the directional, or vector, coverage provided by each end organ. This analysis revealed that the three auditory end organs are organized in a complementary manner that provides broad spatial coverage for detecting particle motion vectors across three dimensions (**Fig. 4a and b**), suggesting a functional partitioning that supports the encoding of vector directionality necessary for underwater sound source localization. To further investigate how the peripheral auditory system alone may confer the capacity for sound source localization, we next tested the hypothesis that the summation of vector activity (i.e., vector weighting^9^) across auditory end organs enables fish to compute directional information from local particle motion cues. When modeling the intact inner ear to excitation along the horizontal plane, hair cells under the vector weighting model were maximally activated when the sound source (i.e., local particle motion) was positioned directly rostral to the fish (**Fig. 4c, *left*, blue line; Video S2**). This closely resembled behavioral sound source localization measurements from fish with an intact inner ear, which exhibited a mean heading angle tightly coupled to the local particle motion field (0°) (**Fig. 4c, *left*, red arrow**). Using this model-based approach, we also investigated how perturbations to the inner ear may alter a fish’s ability to follow local particle motion cues to a sound source. Under monoaural conditions, maximal hair cell activation was estimated at approximately 30° lateral to center (**Fig. 4c, *right*, blue line**), which is similar to the mean heading angles observed during behavioral sound source localization (**Fig. 4c, *right*, red arrow**). Further investigation of individual end organs revealed end organ-specific directional sensitivity, with the saccule followed by the utricle accounting for the majority of directionally sensitive hair cells (**Fig. 4d, *left***), while combinations of end organs revealed enhanced coverage, with the saccule-utricle combination providing directional inputs similar to those of the intact inner ear (**Fig. 4d, *right***).

**Figure 4:**
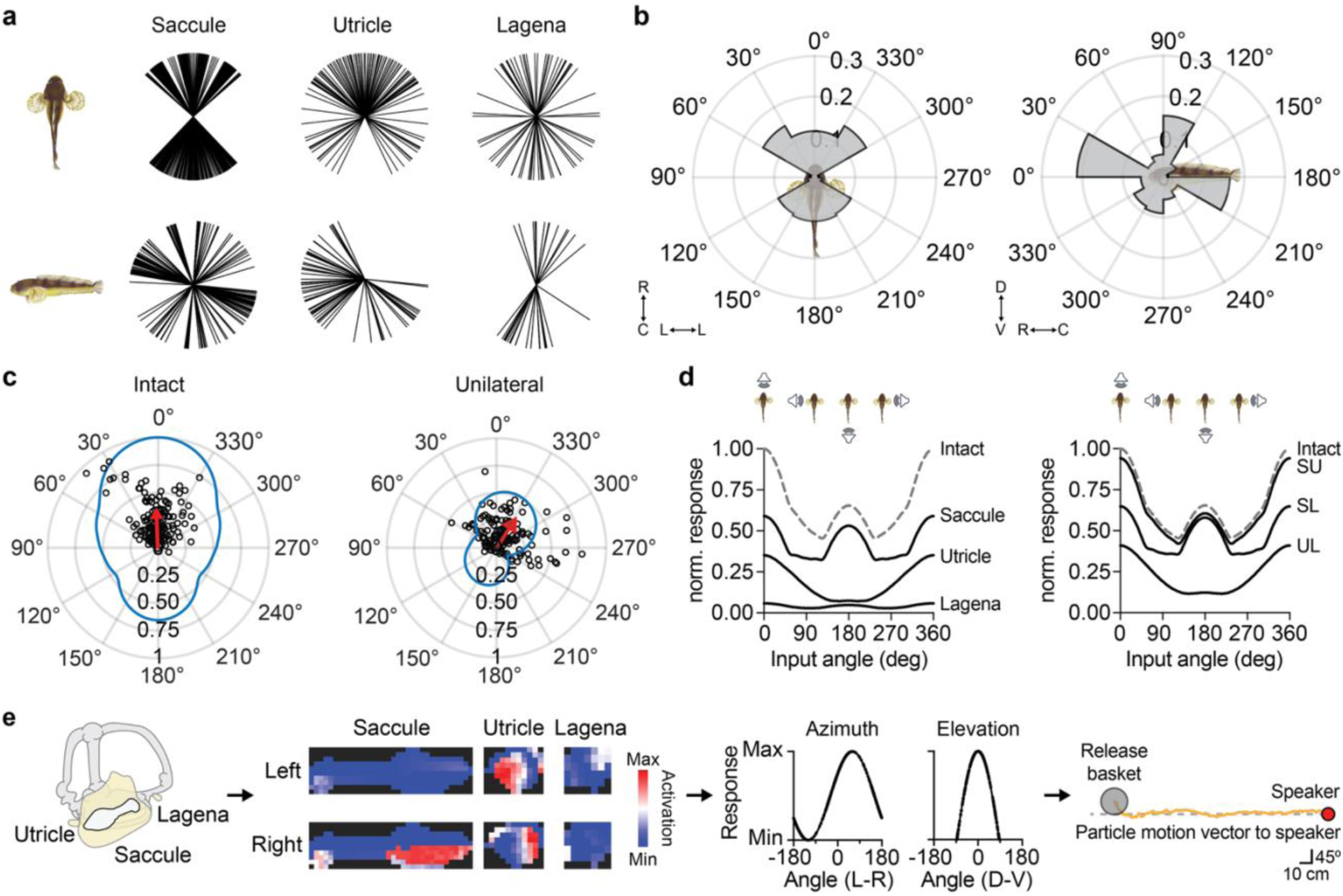
Combinatorial vector weighting is an ancestral mechanism for underwater sound source localization. **a,** Hair cell orientation patterns of 3D-reconstructed sensory epithelia reveal end organ-specific directional sensitivities. Directional sensitivity vectors, estimated from regional averages of hair cell directional sensitivity, are plotted as single lines along the azimuth (top) and elevation (bottom) planes. **b,** Cumulative inner ear hair cell directional sensitivity maps reveal spatial sensitivity patterns along azimuth (left) and elevation (right) planes. Concentric rings represent the proportion of hair cells within a given coverage area. **c,** Vector weighting is a model for hair cell estimation of sound direction that recapitulates mean heading angles observed during behavioral trials (red arrows). Representative directional sensitivity maps based on the vector weighting model (blue line) and behavioral outputs (dots and arrows) for intact (left) and monoaural (right) conditions are shown. All responses are normalized to the max sensitivity of the intact inner ear condition. The black dots represent the normalized velocity and orientation (deg) of fish during sound source localization. **d,** Normalized hair cell response following the vector weighting model for various bilateral inner ear configurations. The relative fish and speaker position for each input angle are represented at the top. Abbreviations are as follows: SU, saccule-utricle; SL, saccule-lagena; and UL, utricle-lagena. **e,** Schematic model of sound source localization via hair cell vector weighting. Abbreviations are as follows: Left (L), Right (R), Dorsal (D), and Ventral (V).

### A conserved ancestral mechanism of sound source localization

In summary, particle motion stimulation of uniquely oriented otolithic end organs leads to differential hair cell activation in response to directional acoustic inputs (**Fig. 4e**). Modeled in this fashion, directional hearing emerges intrinsically via the dot product of the acoustic input vector and the ensemble of hair cell bundle vectors, which is a computation hindbrain neurons receiving convergent hair cell inputs could integrate to produce a net directional vector estimate aligned with local acoustic particle motion (**Fig. 4e**). Importantly, this model can be generalized to account for detection and localization of acoustic sound sources by all jawed fishes (i.e., bony and cartilaginous), which possess otolithic end organs situated in distinct anatomical positions and orientations (**Fig. S6**), including species with and without peripheral ‘specializations’ that enhance auditory capabilities. Thus, this model may represent a conserved ancestral mechanism of sound source localization for jawed vertebrates.

## Discussion

Here, we combined neuroanatomical, behavioral, and theoretical approaches to evaluate sound source localization mechanisms in the plainfin midshipman fish. Collectively, our findings support a distributed model for sound source localization in fishes in which directionally oriented inner ear end organs provide complementary representations of acoustic particle motion that are combined within the ascending auditory pathway to generate a spatially robust representation of the sound field. Neuroanatomical tracing revealed overlapping bilateral projections from all three auditory end organs and convergence onto auditory-sensitive hindbrain neurons, thus providing an anatomical substrate for multi-organ integration. Consistent with this organization, sound source localization was observed in multiple subsets of fish following selective otolith removal and even with input from one ear, demonstrating that neither a single end organ nor bilateral input is strictly required for sound source localization. By modeling the 3D organization of directionally sensitive auditory hair cells, we further showed how vector weighting may provide a general strategy to enable successful sound source localization in fishes. Together, these findings provide a mechanistic framework for acoustic particle motion-based spatial hearing that may represent an evolutionarily ancient strategy of sound source localization.

In teleost fishes, the saccule has historically been considered the primary auditory organ for hearing^30,31^. Our data instead suggest a distributed auditory array for underwater spatial hearing. Resilience to partial sensory loss, including localization after removal of individual organs and, in some cases, with only one ear intact, indicates that *no single end organ is strictly necessary* for source localization. Rather, directional hearing and sound source localization are supported by auditory end organs that redundantly encode the vector properties of acoustic particle motion through populations of directionally tuned auditory hair cells. At the circuit level, convergent projections from these auditory end organs onto overlapping hindbrain octaval nuclei (DOi, DOri, and SOv), which are functionally engaged in response to behaviorally relevant acoustic signals, are early computational centers for vector integration. Collectively, the convergence of auditory inputs onto shared hindbrain nuclei, as observed in other teleost fishes (e.g., sleeper goby^32^ and goldfish^33^), provides the anatomical basis for vector weighting and, importantly, a robust estimate of sound source direction by computing the net vector of particle motion^9^.

Hair cell orientation patterns across the inner ear revealed complementary directional tuning spanning nearly the entire 3D space, providing broad coverage that minimizes acoustic blind spots. Such complementary coverage could resolve the inherent 180° ambiguity of bidirectional particle motion cues by integrating responses across differently oriented hair cell populations, although this possibility remains untested^5,34^. A solution to this ambiguity has also been demonstrated in fishes with specialized connections between the swim bladder and inner ear, which allow combinatorial sampling of acoustic particle motion and sound pressure cues to distinguish opposing directions along the same acoustic axis^35,36^. Indeed, midshipman are known to detect and utilize acoustic sound pressure cues during sound source localization through the transmittance of pressure-induced oscillations of the swim bladder as local particle motion to the inner ear^15,28,37,38^. Yet, while pressure detection mechanisms address the front-back perceptual problem, the complementary hair cell organization identified here provides a framework for understanding how signals from directionally tuned hair cells at the periphery are integrated across otolithic end organs to construct a spatial representation of the acoustic field.

Fishes may further refine localization through behavioral sampling strategies employed during natural swimming. As fish swim forward, they typically incorporate slight oscillatory head and body movements, which may enable them to probe spatial variations in the acoustic field (e.g., Fig. 1f). Such movements could allow fishes to *behaviorally sample the acoustic velocity gradient*, i.e., changes in particle motion amplitude (“loudness”) as they move through the sound field^4^. In the plainfin midshipman, the prolonged advertisement calls produced by type I males from fixed nest sites could facilitate such sampling, providing approaching females with a persistent acoustic reference for comparing cues across successive positions^39,40^. Additionally, side-to-side head movement may help overcome “blind spots” in directional sensitivity by allowing auditory end organs to continuously sample across multiple dimensions. Together, broad peripheral tuning, established swim bladder-mediated pressure detection, and active behavioral sampling may provide complementary sources of information for accurate sound source localization even in acoustically complex environments, yet how these signals are integrated within the auditory pathway remains to be determined.

Regardless, our results reveal a flexible, distributed mechanism for spatial hearing in which sound source localization is achieved through the integration of directionally tuned signals from multiple, partially redundant auditory end organs. This particle motion-based localization likely represents an *ancestral form of vertebrate spatial hearing*, preceding the evolution of sound pressure-mediated localization in both terrestrial tympanic ears and more recently derived fishes with explicit swim bladder-inner ear coupling. This ancestral system confers not only robustness to sensory loss but also the capacity for spatial hearing in complex soundscapes, an evolutionary innovation that may have facilitated the diversification of vertebrate auditory systems.

## Methods

### Animals

Reproductive female midshipman (**Fig. 1a**) were hand-collected during low tides from rocky intertidal beaches in Tomales Bay, CA. Following collection, fish were transported to the Bodega Marine Laboratory (BML) and maintained in recirculating, flow-through saltwater holding tanks supplied with ambient seawater. Before each experiment, we recorded the standard length (cm) and body mass (g) of each fish. Following experimental trials, sex was confirmed by visual inspection of the gonads, and the gonadosomatic index [GSI; defined here as 100 x (gonad mass/(BM – gonad mass))] for each fish was recorded.

### Behavioral experiments

Behavioral trials were conducted outdoors at night (22:00 – 04:00) under dim red light in a circular concrete tank (4m dia., 0.75 m depth, 0.5 m water depth) at BML (**Fig. 1c**). A monopole underwater speaker (UW30, Bosch, Grasbrunn, Germany) was suspended in the center of the tank, 10 cm above the tank floor. To eliminate visual cues that could influence sound source localization, an opaque screen was suspended across the tank diameter directly in front of the speaker, without making contact. Gravid female responses were recorded with a video camera (30 fps) mounted ∼6 m above the tank and positioned with a remote-controlled system prior to each trial. Trials were digitized (Model: A1Max, Digital Watchdog, Tampa, FL, USA) and stored on removable hard drives for subsequent analysis.

The acoustic stimulus was a continuous pure tone whose frequency matched the fundamental frequency (*f0*) of temperature-dependent type I male midshipman advertisement calls (**Fig. 1b**) based on the linear best-fit equation (Eq. 1) according to Brantley and Bass^12^:

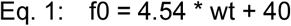

Where *wt* represents the water temperature in degrees Celsius. Pure tones were generated using a function generator (Wavetek, San Diego, CA, USA), amplified (Crown Audio Inc., Elkhart, IN, USA), and calibrated nightly to 130 dB_pk-pk_ re: 1 μPa, which corresponds to the natural sound pressure of male advertisement calls. Calibration was performed with a mini-hydrophone (Model: 8103, Bruel & Kjaer, Norcross, GA, USA) placed 4.5 cm above the tank floor at the center of the release basket (**Fig. 1d**).

To assess the contribution of the three paired inner ear otolithic end organs (saccule, lagena, utricle; **Fig. 2a**) in near-field sound source localization, females underwent unilateral or bilateral end organ otolith removals. Fish were lightly anesthetized in a 0.025% ethyl *p*-aminobenzoate (benzocaine) saltwater bath. A craniotomy lateral to the sagittal crest of the skull was performed to expose the relevant otolithic end organ(s), which were removed with forceps. For sham-operated (control) animals, no otolith was removed following craniotomy. Craniotomies were sealed with parafilm and cyanoacrylate gel, and fish were revived by passing fresh saltwater across the gills until ventilation and swimming resumed. Fish were allowed to recover ≥ 6 hrs before testing. Before each trial, fish were placed individually into holding aquaria filled with water from the experimental tank and allowed ≥30 min of acclimation. Trials began when a fish was released into the 30 cm diameter release basket while the pure tone stimulus was played (**Fig. 1c and 1d**). Trials ended when (1) the fish exhibited a positive phonotactic response (circling in front or contacting the speaker (Supplemental video 1), (2) the fish swam to the arena perimeter (i.e., negative phonotaxis), or (3) the fish remained inactive for ≥5 min. All trials where fish exhibited altered swimming behaviors (e.g., corkscrew or barrel roll swimming) were excluded as this likely indicates unintended effects to vestibular semicircular canals.

### Behavioral analysis

Fish movements were analyzed using ImageJ. Videos were converted to image stacks, and brightness/contrast were adjusted for clarity. Fish positions (x, y; pixels) were tracked using MTrackJ^41^ in 5-frame steps (30 fps capture), beginning one step before the fish left the release basket and ending upon phonotactic response (See classifications in *Experimental protocol*), similar to previous midshipman sound source localization studies^15–17^. The speaker’s position was marked as the origin for reference.

Positional data were exported to MATLAB and converted to cm, with the speaker centered at ( 0,0). From these trajectories, the following metrics were calculated: the fish’s distance (*d*; cm) relative to the underwater sound source (Eq. 2), instantaneous velocity (*v*; cm/s) during movements (Eq. 3), orientation error (degs) relative to the speaker (Eq. 4), and angular velocity (*ω*; degs/s) during movements (Eq. 5).

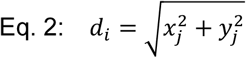

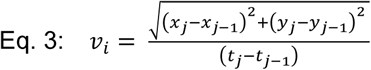

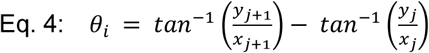

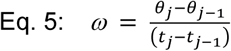

For these equations, *x* and *y* represent the fish’s position (cm), *t* represents the time (s), and *θ* represents the orientation error (deg) at the *j*^th^ frame. Finally, the fish’s preferred orientation 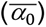 was computed as the mean orientation error following Eq. 6, where θ_j_ represents the orientation error in radians.

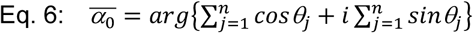

### Neural tract tracing

Neuroanatomical tracing was performed using single or multiple bulk nerve fills of otolithic end organs with neurobiotin, biocytin, or fluorescent dextrans following published protocols^24,42,43^. Briefly, fish were anesthetized in 0.025% benzocaine dissolved in seawater. Craniotomies were then performed to expose the sensory macula or afferents, and tracers were applied to these areas. Preparations were sealed with parafilm and Vetbond to maintain watertight conditions. After survival times of 12-96 hrs (depending on the tracer), fish were transcardially perfused with cold teleost Ringer’s solution, followed by 4% paraformaldehyde and 1% glutaraldehyde in 0.1 M phosphate buffer (PB; pH 7.2). Brains were postfixed for 1 hr, cryoprotected in 30% sucrose in PB, and embedded in OCT. Embedded brains were stored at −80°C until sectioning.

For chromogenic labeling, brains were sectioned at 50 µm and mounted on subbed slides. Slides were washed 4×10 min in 0.1 M phosphate-buffered saline (PBS), incubated with an Elite Vector kit using 0.1% diaminobenzidine (DAB) substrate solution, counterstained with cresyl violet, and coverslipped. For fluorescence visualization of neurobiotin, glutaraldehyde was omitted from the fixative, and brains were sectioned at 25 µm. Sections were washed in 0.1 M PBS, incubated in streptavidin Alexa Fluor 594 or Neutravidin Texas Red (1:1000; Invitrogen) in PBS for 2 hrs, then washed 4×10 min in PBS with 0.1% Triton X-100. Sections were further incubated for 25 min in fluorescent Nissl stain (1:100, Deep Red NeuroTrace, Invitrogen) in PBS. Slides were coverslipped with Prolong Gold Antifade Reagent containing 4,6-diamidino-2-phenylindole (DAPI) nuclear counterstain (Invitrogen), sealed with nail polish, and stored in the dark at 4°C until imaging. For multi-end organ labeling, craniotomies were performed, and combinations of dextrans (3k, 10k; Alexa Fluor 488, 568, Texas Red, fluorescein) or neurobiotin (unlabeled or 350) were used to bulk fill end organ nerves or sensory maculae unilaterally. Survival times ranged from 24-96 hrs, after which tissue was processed as above for fluorescence visualization.

### Brain activation and visualization

Female midshipman were anesthetized in 0.025% benzocaine in seawater and paralyzed with pancuronium bromide (0.5 mg/kg). Fish were then mounted onto the shaker table, which was equipped with recirculating seawater, and secured with a plastic screw clamp. An MS-DOS program^44^ was used to optimize contributions of four motors oriented in three dimensions, which served to provide particle motion stimulation of the inner ear. Particle motion stimuli were randomly presented intermittently for 30 minutes (varying between 30, 60, or 90 seconds of stimulus ON/OFF) along the midline (front-back) plane. Control animals underwent the same protocol; however, they were not stimulated.

cFOS immunohistochemistry (IHC) followed published protocols from our groups^45,46^. Two hours post-stimulation, fish were anesthetized in 0.025% benzocaine dissolved in seawater and transcardially perfused with ice-cold teleost Ringer’s, followed by 4% paraformaldehyde in 0.1 M PB. Brains were removed, post-fixed for 1 hr, rinsed, cryoprotected, sectioned at 25 µm, and collected onto superfrost slides. Following sectioning. slides were brought to room temperature, the perimeter was traced with a hydrophobic pen, and rinsed 3×10 min in PBS. Slides were then incubated for 1 hr in blocking solution (PBS with 0.3% Triton X-100 and 10% normal donkey serum; PBS-DS). Following blocking, slides were incubated for 16-17 hr at room temperature in PBS-DS containing rabbit anti-cFOS (1:2,000; lot No. C2510; Santa Cruz Biotechnology) and mouse anti-Hu, a neuronal somata marker (1:2,000; Molecular Probes). After incubation, slides were rinsed 5×10 min in PBS with 0.5% normal donkey serum, then incubated for 2 hr at room temperature with PBS-DS containing donkey anti-rabbit conjugated to Alexa Fluor 568 (1:200; Life Technologies) for cFos and donkey anti-mouse conjugated to Alexa Fluor 488 (1:200, Life Technologies) for Hu. Slides were rinsed 4×10 min in PBS, coverslipped using ProLong Gold with DAPI, sealed with nail polish and stored in the dark at 4°C until imaging.

### Hair cell staining

Fish were anesthetized in 0.025% benzocaine dissolved in seawater and transcardially perfused with ice-cold teleost Ringer’s solution, followed by 4% paraformaldehyde in 0.1 M PB. Inner ear epithelia were dissected, post-fixed for 1 hr, rinsed, and stored in PB with 0.3% sodium azide at 4°C. Later, epithelia were stained with phalloidin (Invitrogen cat. No. R415) diluted 1:40 in PBS for 1 hr, rinsed in 0.1 M PBS, and mounted apical-side down on coverslips using Fluoromount-G mounting media (Southern Biotech cat. No. 0100-01). Slides were sealed with nail polish and stored in the dark at 4°C until imaging.

### Fluorescence microscopy

Images were acquired using an Olympus BX61 epifluorescent microscope equipped with DAPI, fluorescein isothiocyanate (FITC)/CY2, m-Cherry-Texas Red, and Cy 5.5 filter sets (Chroma, Bellows Falls, VT) and a Hamamatsu C8484-03G02 digital CCD camera, controlled with MetaMorph imaging software (Molecular Devices, Sunnyvale, CA). Multifluorescent images were collected sequentially using 60x or 40x oil-immersion objectives. Z-stacks were acquired in 0.2 µm or 0.3 µm steps to capture neuronal terminals. Single-channel z-stacks were projected into maximum-intensity images and overlaid in MetaMorph. Images were labeled and contrast-adjusted in Adobe Photoshop.

For cFOS-ir analysis, auditory nuclei were identified at low magnification using GFP and DAPI filters before imaging with a 20X objective. Exposure times and light levels were held constant across all conditions. Each micrograph was imaged consecutively (Texas Red, then GFP, then DAPI). Z-stacks were acquired with 1 μm thickness, and maximum-intensity projections were generated in ImageJ. cFOS-immunoreactive (cFOS-ir) neurons were quantified manually with a custom ImageJ macro^47^. Background thresholds were determined individually, and cFOS-ir cells were confirmed by co-labeling with anti-Hu (neuronal soma) and DAPI (nuclei). The mean number of cFOS-ir neurons per section per nucleus was calculated for each animal. Quantification was performed blind to exposure conditions. The caudal extent of DOri was defined by its appearance at the octavolateralis efferent nucleus and sampled rostrally until its disappearance, while the SOv was identified medial and ventral to DOri throughout most of its extent.

### Hair cell directional sensitivity and modeling

An adult female midshipman was stained with 5% Phospho-Tungstic Acid for 72 hr and scanned using a Skyscan1172 microCT scanner at 7.24 μm/pixel resolution. The fish was placed in a silicone cylinder padded with Kimwipes to minimize movement. Digital volumes were reconstructed in NRecon software. We segmented the epithelial surfaces of the saccule, utricle, and lagena in 3D Slicer (www.slicer.org) and exported them as stereolithography (STL) files. In MATLAB (v. 2023a), a three-dimensional (least squares) planar curve was fit to each surface. Directional sensitivity patterns of hair cells were digitized^33,34^ on a 100 by 100 μm grid and projected onto the corresponding curve surfaces (**Fig. S5c**). Vector analysis removed the normal component, retaining the tangent vector representing each hair bundle’s direction of maximal excitation in three-dimensional space.

The total response of the otolithic end organ associated auditory hair cells was obtained using a three-dimensional dot product between the unit vector describing hair cell bundle directional sensitivity (*HB_i_*) and a unit input vector in the horizontal plane, *I(*θ). When the dot product equals one, these two vectors are aligned, indicating that the hair cell is maximally stimulated. A dot product between zero and one indicates that the hair cell is only partially activated; for example, cos(30) would represent 0.87. Finally, if the dot product between a hair cell directional sensitivity vector and the unit input vector is negative, the hair cell was not activated, and the magnitude of that response was set to zero. The total response, *R(θ)*, for any given input vector orientation was modeled as the sum of the simulated responses for each individual hair cell across end organs included in the analysis. This can be summarized in Equation 7 below, where *n* represents the total number of hair cell sensitivity vectors included in the model.

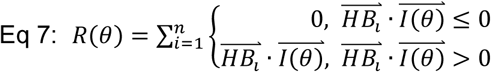

The unit input vector can then be reoriented in the horizontal plane to generate the response profiles shown in Figure 5c-d. However, importantly, the input vector could be oriented in any plane. Response profiles were all normalized to the maximum response for an intact ear.

### Quantification and statistical analysis

All statistical analyses were performed in MATLAB, with a significance threshold of α = 0.05. Unless indicated otherwise, all data are depicted as means, and error bars represent ± SEM. A one-way ANOVA (MATLAB anova1) was performed to compare treatments for time (s) to localize the sound source, distance traveled (cm), velocity (cm/s), and angular velocity (deg/s), followed by Tukey’s HSD post-hoc testing (MATLAB multcompare) to compare differences between treatment groups. The preferred orientations between treatment groups were compared using a one-way ANOVA followed by Tukey’s HSD post-hoc testing.

## Data and code availability

All data and custom MATLAB and R code used in this report are available at: XXX

## Lead contact

Further information and requests for resources and data should be directed to and will be fulfilled by the Lead Contacts, Loranzie S. Rogers, Paul M. Forlano, and Joseph A. Sisneros.

## Acknowledgments

The authors thank the Bodega Marine Laboratory for laboratory support while conducting these experiments. Funding for this work was provided by National Science Foundation grants IOS 1456700 (J.A.S.) and NSF IOS-1456743 (P.M.F.), Tow Professorship Award (P.M.F.), Erik B. Fries Endowed Fellowship Fund Award, the H. Keffer Hartline and Edward MacNichol, Jr. Fellowship Award, and the Laura and Arthur Colwin Endowed Summer Research Fellowship Fund Award to support summer research as a Whitman Investigator at the Marine Biological Laboratory (J.A.S. and P.M.F), the National Institutes of Health NIH DC00092 (A.H.B.), the National Science Foundation Graduate Research Fellowship Program DGE 21-46756 (E.B.), the Burroughs Wellcome Fund (LSR), Helen Hay Whitney Foundation (LSR), and HHMI Hanna Gray Fellows Program (LSR). This material is based in part on work done while P.M.F. served at the National Science Foundation.

## Author contributions

Conceptualization, A.D.B., P.M.F., and J.A.S.; Methodology, L.S.R., J.T.P., A.H.B., A.D.B., P.M.F., and J.A.S.; Investigation, L.S.R, J.T.P., N.L.R., E.B., B.J.V, S.B., T.Q., O.C. R.A.M., J.L.D, P.M.F., and J.A.S.; Visualizations, L.S.R. and J.T.P.; Writing – Original Draft, L.S.R. J.T.P, P.M.F., and J.A.S.; Writing – Review & Editing, All authors; Funding Acquisition, A.D.B., P.M.F., J.A.S.; Supervision, P.M.F., and J.A.S.

## Supplementary figures

**Supplemental figure 1:**
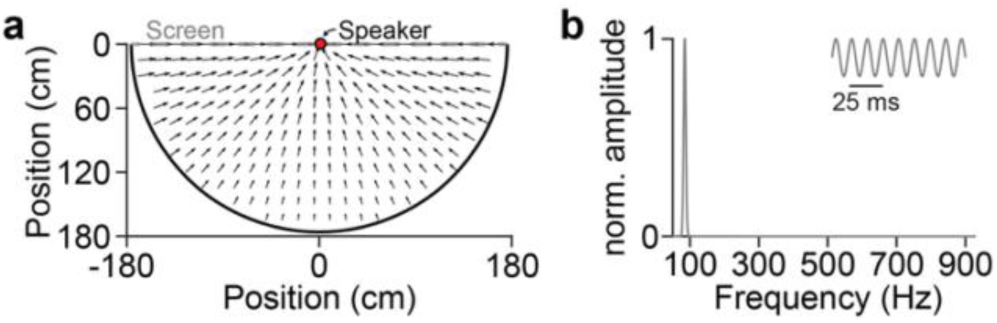
Characterization of acoustic sound field and stimulus. **a**, Model of particle motion produced by an underwater sound source. The length of the arrows represents the strength of particle motion. While this is a model, our previous work characterizing the underwater sound field has shown that the tank acoustics follow the model^16^. **b**, Example of an 85 Hz pure tone signal used during sound source localization behaviors. The inset illustrates the waveform of the continuous sinusoidal signal.

**Supplemental figure 2:**
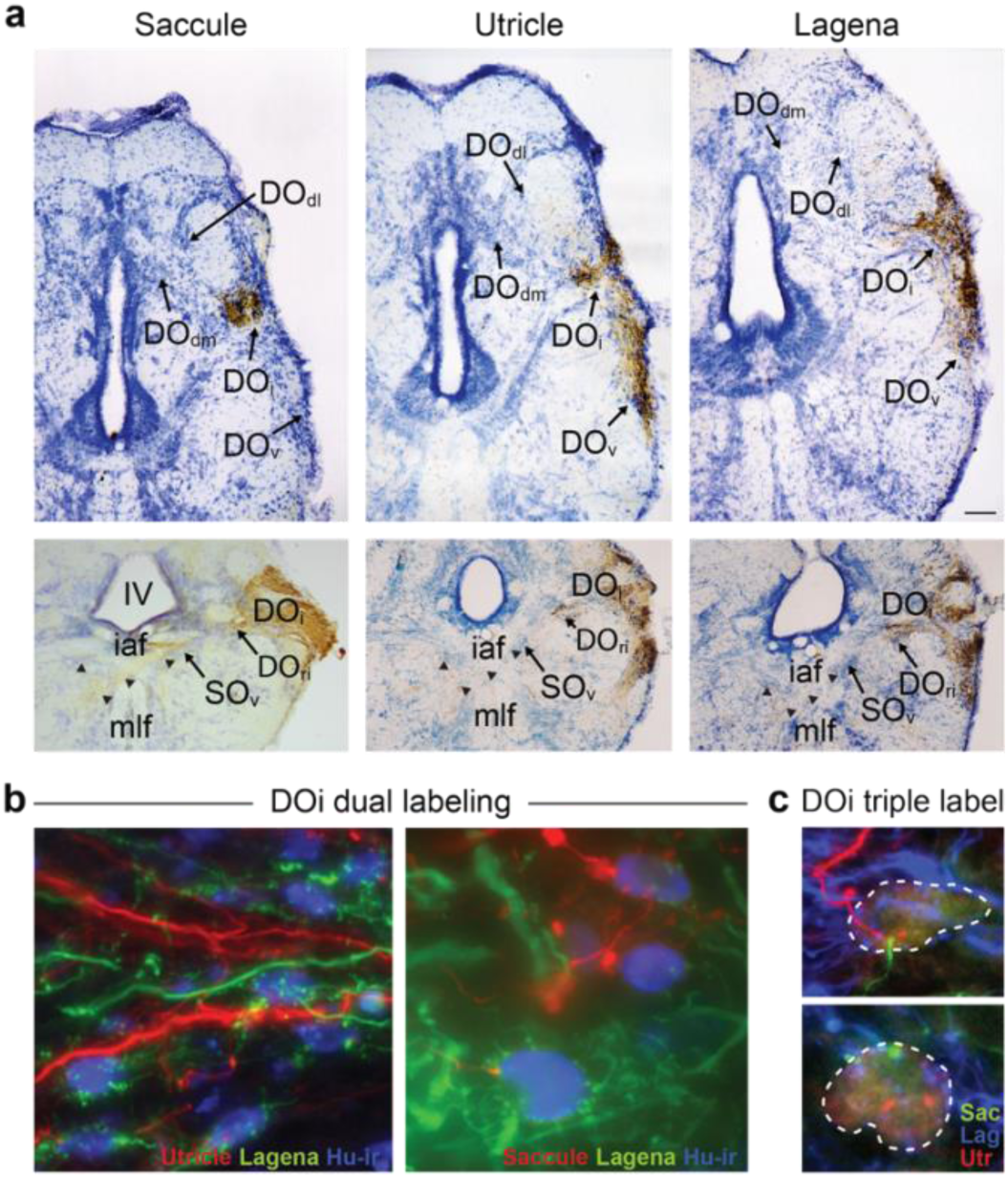
Auditory inner ear end organ projections to the auditory hindbrain. **a**, Auditory end organ projections of the saccule, utricle, and lagena to the descending and secondary octaval nuclei. Transneuronal biocytin labeling of end organ-specific branches of the VIII cranial nerve. Abbreviations: intermediate division of the descending octaval nucleus (DOi), rostral intermediate division of the descending octaval nucleus (DOri), ventral division of the descending octaval nucleus (DOv), dorsolateral division of DO (DOdl), dorsomedial division of DO (DOdm), ventral division of the secondary octaval nucleus (SOv), internal arcuate fiber tract (iaf), and medial longitudinal fasciculus (mlf). Scale bar = 100 μm. **b**, Fluorescent micrographs illustrating dual neurobiotin-conjugated backfills of auditory nerve fibers projecting to shared nuclei within the intermediate division of the descending octaval nucleus (DOi). **c**, Fluorescent micrographs illustrating triple neurobiotin-conjugated backfills of auditory nerve fibers projecting to shared nuclei within the intermediate division of the descending octaval nucleus (DOi).

**Supplemental figure 3:**
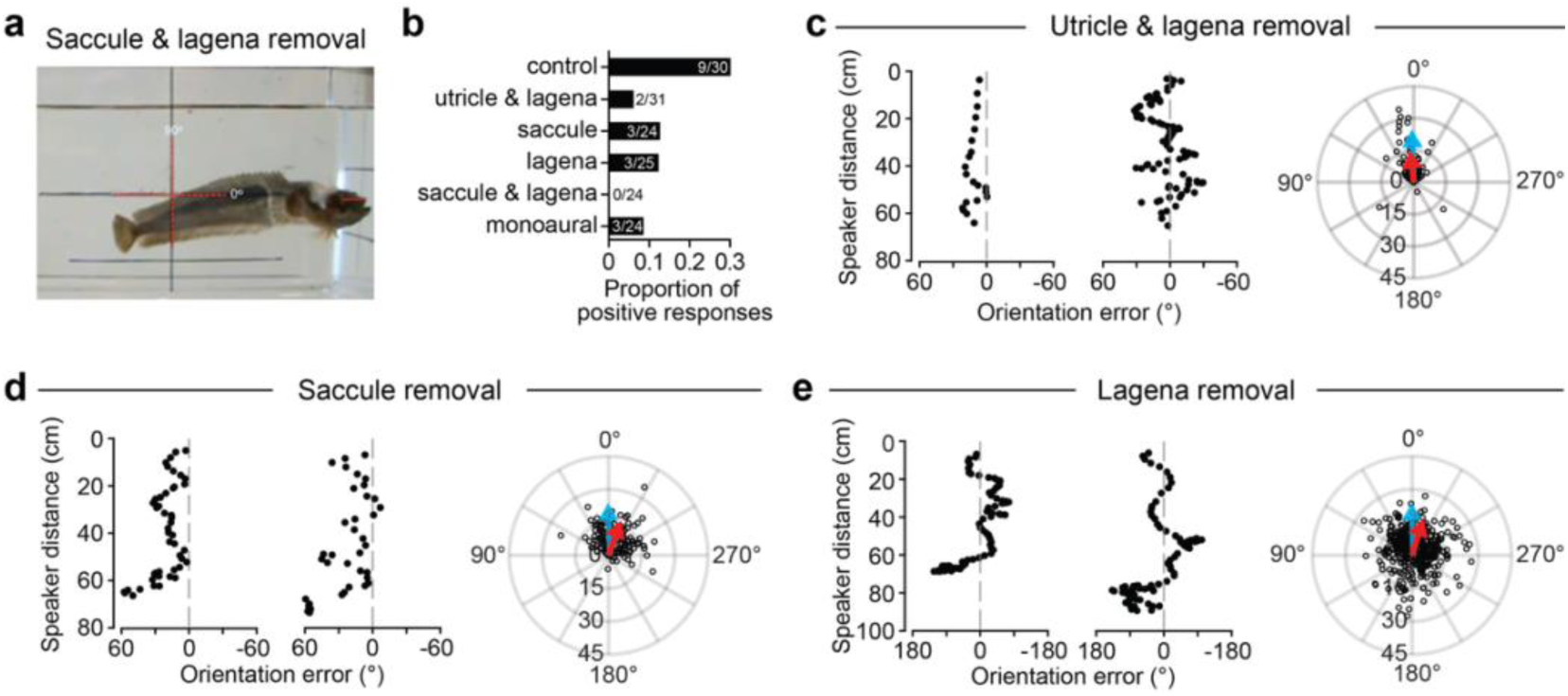
Sound source localization following otolithic end organ removal. **a**, Female midshipman exhibit normal, upright swimming behavior following otolithic end organ removal, similar to sham-operated and non-operated fish. Shown here is following saccular and lagenar otolith removal. **b**, Proportion of fish that exhibited positive phonotaxis and sound source localization for each auditory end organ removal treatment. **c**, Bilateral utricle and lagena removal. **d**, Bilateral saccule removal. **e**, Bilateral lagena removal. For all panels, *Left:* Orientation errors of fish relative to distance from the sound source. Circles represent individual orientation errors along a fish’s path to the sound source. The gray line represents in line with the sound source’s particle motion field. *Right*: Preferred orientation of fish relative to the sound source during near-field sound source localization. The open circles represent the velocity (cm/s; concentric rings) and orientation error (degs) of fish during sound source localization. The red arrow corresponds to the average orientation error of removal-treatment fish movements relative to the sound source, with the line extending to the average velocity (cm/s), while the blue arrow represents control fish.

**Supplemental figure 4:**
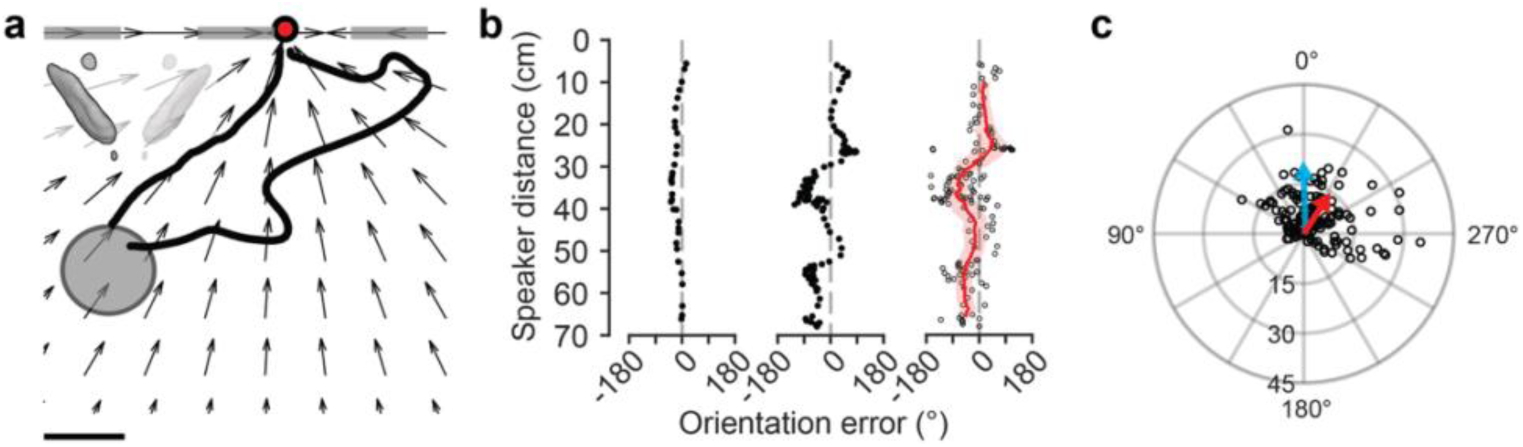
Midshipman can localize sound using only monaural auditory inputs. **a**, Swim trajectories of reproductive female midshipman during near-field sound source localization with input from only one ear (inset). Here, the transparent end organs indicate the removed end organs, the gray circle indicates the release basket, the red dot marks the position of the underwater speaker, and the gray dashed line denotes the opaque barrier used to block visual cues. **b**, Orientation error profiles for individual fish as a function of distance from the sound source. Open circles represent instantaneous orientation errors along the approach path to the sound source, the red line shows the moving mean, and the shaded regions indicate the moving standard error of the mean (SEM). **c**, Preferred orientation of fish relative to the sound source during near-field sound source localization. The open circles represent the velocity (cm/s; concentric rings) and orientation error (degs) of fish during sound source localization. The red arrow corresponds to the average orientation error of all unilateral removal fish movements relative to the sound source, with the line extending to the average velocity (cm/s), while the blue arrow represents control fish.

**Supplemental Figure 5:**
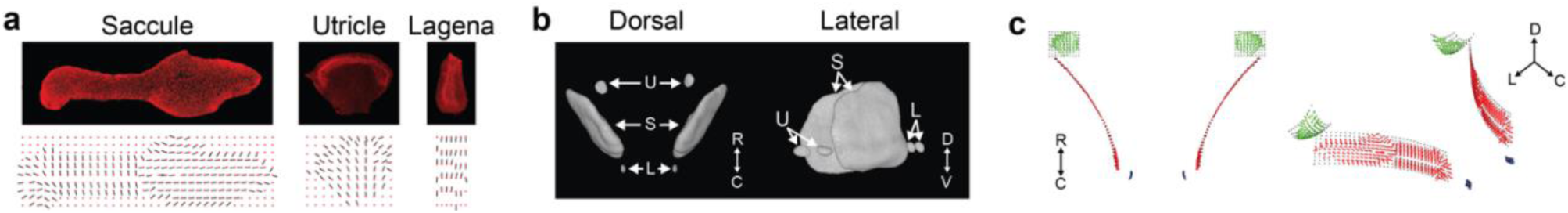
Development of vector weighting model. a, Determination of directional sensitivity across sensory epithelia. Here, phalloidin-stained sensory epithelia (top) were used to determine average hair cell directional sensitivity (bottom; black lines) in 100 × 100 μm grids (bottom; red dots). **b,** 3D representations of plainfin midshipman otolithic end organs and sensory epithelia. Sensory epithelia were segmented from micro-CT scans via diceCT methods. Abbreviations are as follows: *S,* saccule; *U,* utricle; *L,* lagena; *R,* rostral; C, caudal; *D,* dorsal; and *V,* ventral. **c,** 3D rendering of hair cell directional sensitivity. Here, 2D hair cell maps were projected onto 3D sensory epithelia segmentations.

**Supplemental Figure 6:**
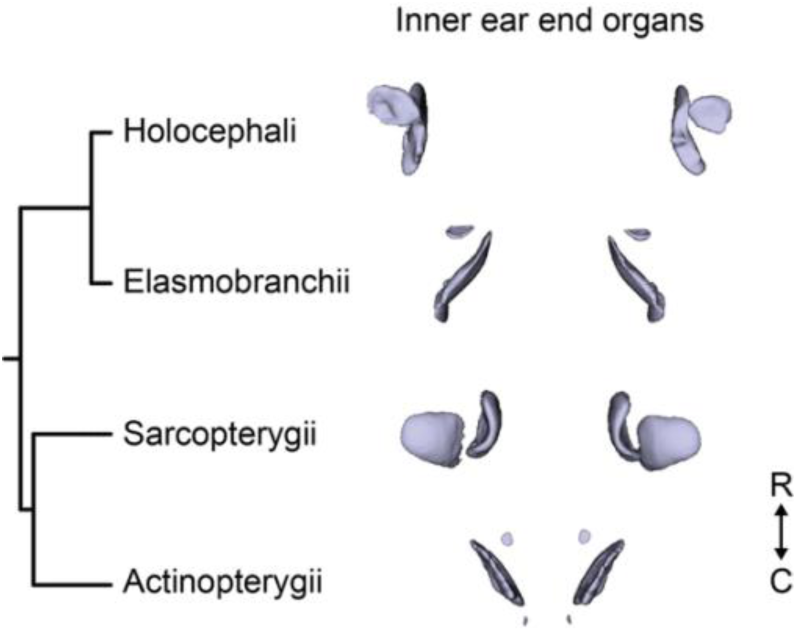
Unique spatially oriented auditory end organs may support sound source localization across fishes. Phylogenetic comparison of fish otolithic inner ear morphology reveals common 3D spatial orientations that likely support vector weighting as a model for directional hearing.

**Supplemental Vidoe 1: Sound source localization of control female midshipman.** *Left*, Original overhead video of gravid female midshipman sound source localization behavior. *Right*, Overlay of fish trajectory during sound source localization behavior.

**Supplemental Video 2: Vector-weighting model.** Hair cell activation as a function of sound source direction. Under the vector-weighting model, hair cell activation across end organs reveals differential activation dependent upon sound source direction.

